# NMDA receptor gating implements multiplicative gain modulation in medial entorhinal conjunctive cells

**DOI:** 10.64898/2026.12.11.773380

**Authors:** Ivan Mysin

**Affiliations:** Institute of Theoretical and Experimental Biophysics, Russian Academy of Sciences, Pushchino, Russia Laboratory of Systemic Organization of Neurons

**Keywords:** medial entorhinal cortex, conjunctive cells, grid cells, NMDA receptor, magnesium block, multiplication, gain modulation, Fokker–Planck

## Abstract

Conjunctive cells in the medial entorhinal cortex combine spatial variables, and their firing is well described by the product of the corresponding tuning curves. Because synapses sum currents, a product requires a nonlinear interaction between the two input pathways. NMDA-receptor gating has been proposed as a mechanism for multiplicative gain modulation, but whether it accounts for conjunctive cells remains untested. We show that the voltage-dependent magnesium block of the NMDA receptor provides a graded gain control: an AMPA input relieves the block, so an NMDA input is amplified in proportion to it, making the firing rate approximately multiplicative. We model the population with a Fokker–Planck equation for the membrane-potential distribution of leaky integrate-and-fire neurons. The model reproduces the conjunctive responses of head-direction, centre-bearing, centre-distance, and grid cells on realistic foraging trajectories, as well as the measured tuning properties of these cell types and the multiplicative scaling of head-direction tuning by centre bearing. Removing the magnesium block abolishes the interaction. Both inputs may carry both receptor types, but multiplication requires different receptor compositions; identical compositions are nearly additive. The effect is robust across physiological running speeds and requires subthreshold inputs and stimuli slower than the membrane and NMDA time constants. The model offers a unified account of conjunctive cell types and their supralinear responses, and predicts the effects of NMDA-receptor blockade and hyperpolarization.

## 1 Introduction

Navigation depends on cell populations that represent position, direction, and the geometry of the environment. In the medial entorhinal cortex (MEC), grid cells fire at multiple locations arranged on a hexagonal lattice [21, 25], head-direction cells signal allocentric heading [66], and border cells mark proximity to environmental boundaries [63]. Egocentric spatial signals are also present in parahippocampal cortex [31, 70], and in the deeper layers of MEC, centre-bearing cells fire as a function of the angle between the animal’s heading and the direction of the environment’s centre, while centre-distance cells fire as a function of the distance to that centre [34]. These cell types are usually treated as separate channels, each carrying one variable. Their intermingling and dense local connectivity suggest, however, that the variables are combined within individual neurons.

The combination is observed. Sargolini et al. [58] described conjunctive grid × head-direction cells in the deep layers that fire only when the animal is both inside a grid field and facing the cell’s preferred direction. Deeper recordings have since identified neurons tuned jointly to head direction and egocentric centre bearing, to centre bearing and centre distance, and to all three variables [34], while nongrid cells carry conjunctions of spatial and non-spatial features [16, 26]. The quantitative signature is not merely responsiveness to two variables: the joint tuning surface is well described by the product of the corresponding one-dimensional tuning curves, *r* ≈ *k f*_*A*_*f*_*B*_. The response is weak when either variable is far from its preferred value and grows multiplicatively as both approach their optima. This product structure is what distinguishes a conjunctive cell from one whose firing is merely modulated by a second variable, and it is what a mechanism has to explain.

The difficulty is that chemical synapses add. A presynaptic train produces a conductance, conductances sum, and the firing rate is a nonlinear but scalar function of the total current. If two inputs *A* and *B* converge independently, the cell sees a current proportional to *g*_*A*_*A* + *g*_*B*_*B* and fires at *F* (*g*_*A*_*A* + *g*_*B*_*B*). The level sets of such a response are straight lines in the (*A, B*) plane, whereas those of a product are hyperbolas; no output nonlinearity *F* can convert one family into the other. Multiplication therefore requires that one input change the gain with which the other is transmitted. Active dendrites can produce such a gain change through NMDA spikes and branch-specific nonlinearities [5, 32, 33, 46, 48, 62, 64, 65], and dendritic integration contributes to grid-cell firing [60]. Conductance-based gain modulation can multiply a response by a background or shunting conductance [13, 17, 36, 50, 56, 57], and multiplicative gain fields are a classical example of single-neuron multiplication [1, 55]. At the population level, mixed selectivity can support flexible readout without assigning multiplication to any single cell [2, 20, 54]. These accounts differ in what they require—suprathreshold dendritic events, a specified modulatory conductance, or a decoder.

NMDA receptor voltage dependence is a natural candidate. Mel proposed that NMDA-rich dendrites can implement an approximate sum-of-products operation and support pattern discrimination [37, 38]; Kepecs and Raghavachari proposed that an NMDA-rich pathway can gate an AMPA-rich pathway and multiplicatively increase its gain [30]; and Poleg-Polsky and Diamond demonstrated NMDAR-dependent multiplicative scaling in retinal ganglion cells [47]. These studies establish that the operation is biophysically possible. What remains open, to our knowledge, is whether it quantitatively accounts for the conjunctive cells of the MEC, whose tuning has been measured. Here we test this question. At resting potentials the NMDA channel is largely blocked by Mg^2+^, and depolarization relieves the block [29, 35, 69]; NMDA conductances are prominent in entorhinal neurons, where they support graded persistent activity [18, 19]. If input B arrives through AMPA and input A through NMDA, B depolarizes the cell, relieves the block, and raises the conductance available to A. The effective gain of A is proportional to *B*(*V*), and the NMDA current is proportional to *A* × *B* over the subthreshold window in which *B*(*V*) grows approximately linearly with depolarization. The mechanism requires an asymmetry between the pathways, one AMPA-dominated and the other NMDA-dominated; with symmetric receptor composition both inputs would be gated similarly and the interaction would weaken.

Testing this hypothesis requires averaging a voltage-dependent conductance over the membrane-potential distribution of a fluctuating neuron, not evaluating it at a mean voltage. We therefore describe a population of leaky integrate-and-fire neurons by a Fokker–Planck equation for the density *P* (*V, t*), in physiological units (*C*_*m*_ = 1 *µ*F/cm^2^, *g*_*L*_ = 0.1 mS/cm^2^, *E*_*L*_ = −60 mV, *V*_th_ = −45 mV, [Mg] = 1 mM, *γ* = 0.062 mV^−1^), and compute the NMDA current as *g*_NMDA_ *s*_*A*_ ⟨*B*(*V*)(*E*_NMDA_ −*V*)⟩, averaged over *P* (*V*) [6, 23]. The nonlinearity of *B*(*V*) is thus kept inside the population average rather than linearized away. Inputs are analytic tuning curves with parameters taken from recordings—head direction, centre bearing, centre distance, and grid phase—and the model is driven both by static combinations of input rates and by realistic rat trajectories. Activity-dependent synaptic dynamics [67] further bound the linear range. We then compare the model’s tuning metrics with those used to describe the experimental cells: half-widths and mean vector lengths, gridness, field size and spacing, and the multiplicative scaling of head-direction tuning by centre bearing.

The model produces an approximate multiplicative interaction. It reproduces the conjunctive responses of head-direction × centre-bearing, centre-bearing × centre-distance, and head-direction × grid cells on realistic trajectories, and it reproduces the measured tuning properties of these cell types. The interaction requires asymmetric AMPA:NMDA compositions, is robust across physiological running speeds, and disappears when the magnesium block is removed. It also yields testable predictions: blocking NMDA receptors with APV should abolish the supralinearity of conjunctive cells while leaving their component tuning intact, and hyperpolarizing the cell should reduce the conjunction more than the individual responses. More generally, the result identifies voltage-dependent conductance gating as a biophysical operation that can implement multiplicative gain modulation wherever a neuron receives inputs of different receptor composition. The mechanism itself is not new; to our knowledge, what is new is the quantitative account of the conjunctive cells, built from their measured tuning and tested against the metrics used to describe them.

## 2 Results

### A minimal mechanism for multiplication

Figure 1a outlines the proposed circuit. Two input pathways converge on a single excitatory cell. Input B arrives through AMPA receptors and provides a depolarizing, approximately linear conductance. Input A arrives through NMDA receptors, whose conductance is gated by the extracellular magnesium block *B*(*V*) and therefore grows with depolarization. Because input B sets the depolarization, it controls the effective gain of input A: the NMDA current is *I*_*A*_ ∝ *s*_*A*_ *B*(*V*)(*E*_NMDA_ − *V*), so the factor multiplying the presynaptic drive *s*_*A*_ rises with the drive *s*_*B*_ of the other input.

**Figure 1.**
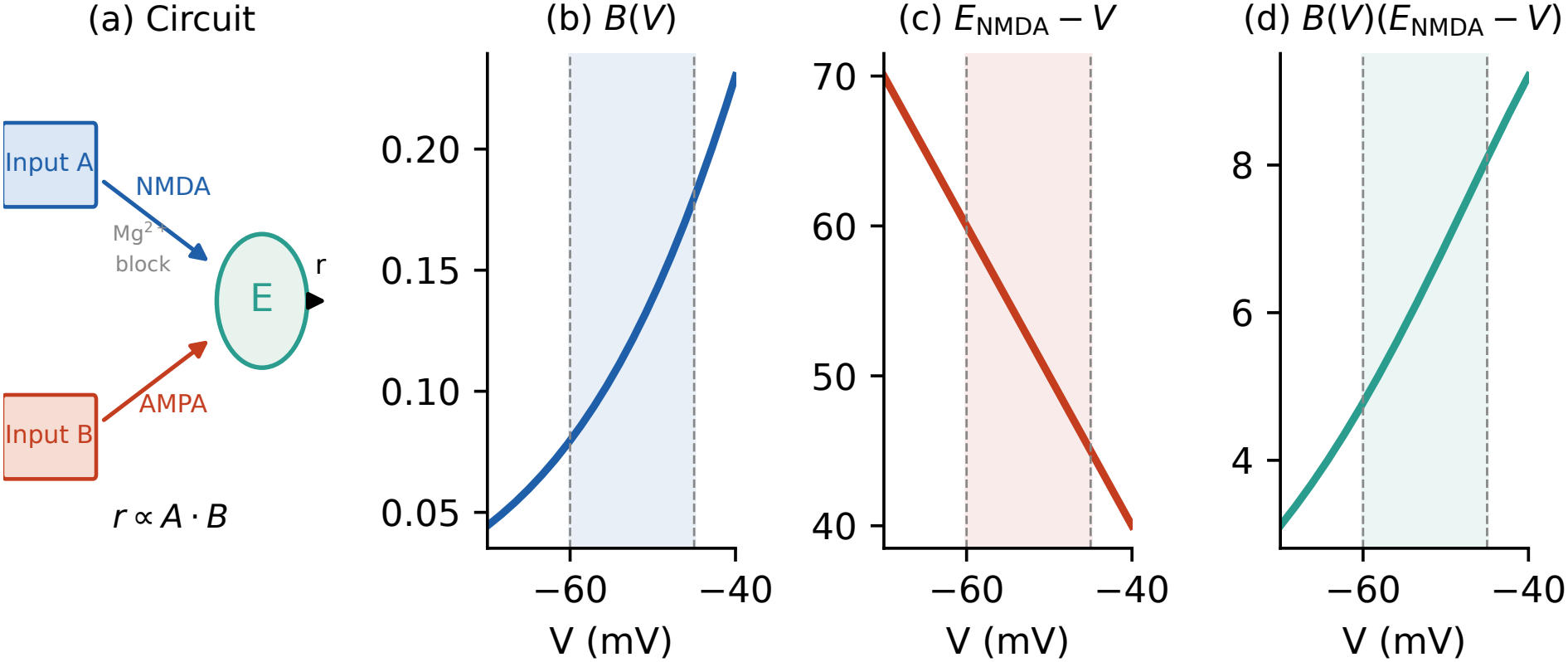
A minimal mechanism for multiplication. (a) Input B depolarizes the cell through AMPA receptors and relieves the magnesium block of the NMDA receptors that carry input A, so that the effective gain of A is set by B. (b) Fraction of unblocked NMDA channels, *B*(*V*). (c) Driving force of the NMDA current. (d) Effective gain *B*(*V*)(*E*_NMDA_ − *V*) of input A. Shaded regions mark the physiological window between the resting potential (−60 mV) and threshold (−45 mV).

Panels b–d of Figure 1 quantify this gain over the physiological voltage range between the resting potential (−60 mV) and threshold (−45 mV). The magnesium block rises from *B* = 0.08 at rest to *B* = 0.18 at threshold, the driving force *E*_NMDA_ −*V* falls from 60 to 45 mV, and their product—the effective gain of input A—increases almost linearly across the working window. This near-linearity is what makes the interaction multiplicative rather than sigmoidal.

### The cell approximates a product

We first characterized the steady-state response to constant input rates. A population of leaky integrate-and-fire neurons was driven by input A through NMDA and input B through AMPA, and the stationary firing rate was obtained from the Fokker–Planck equation (Methods). Scanning the two presynaptic rates produced a graded, monotone response surface (Figure 2a, Table 1).

**Table 1.** Steady-state response surface *r*(*r*_*A*_, *r*_*B*_) **in Hz.** Input A is delivered through NMDA, input B through AMPA.

| *r<sub>A</sub>* \ *r<sub>B</sub>* | 0 | 1 | 2 | 4 | 6 | 8 |
|---|---|---|---|---|---|---|
| 0 | 0.00 | 0.00 | 0.00 | 0.00 | 0.00 | 0.27 |
| 1 | 0.00 | 0.00 | 0.00 | 0.00 | 0.12 | 3.77 |
| 2 | 0.00 | 0.00 | 0.00 | 0.03 | 2.00 | 12.7 |
| 4 | 0.00 | 0.01 | 0.14 | 4.36 | 16.8 | 27.9 |
| 6 | 0.19 | 1.43 | 5.35 | 18.0 | 28.6 | 36.9 |
| 8 | 4.63 | 10.7 | 17.0 | 27.7 | 36.0 | 43.2 |

**Figure 2.**
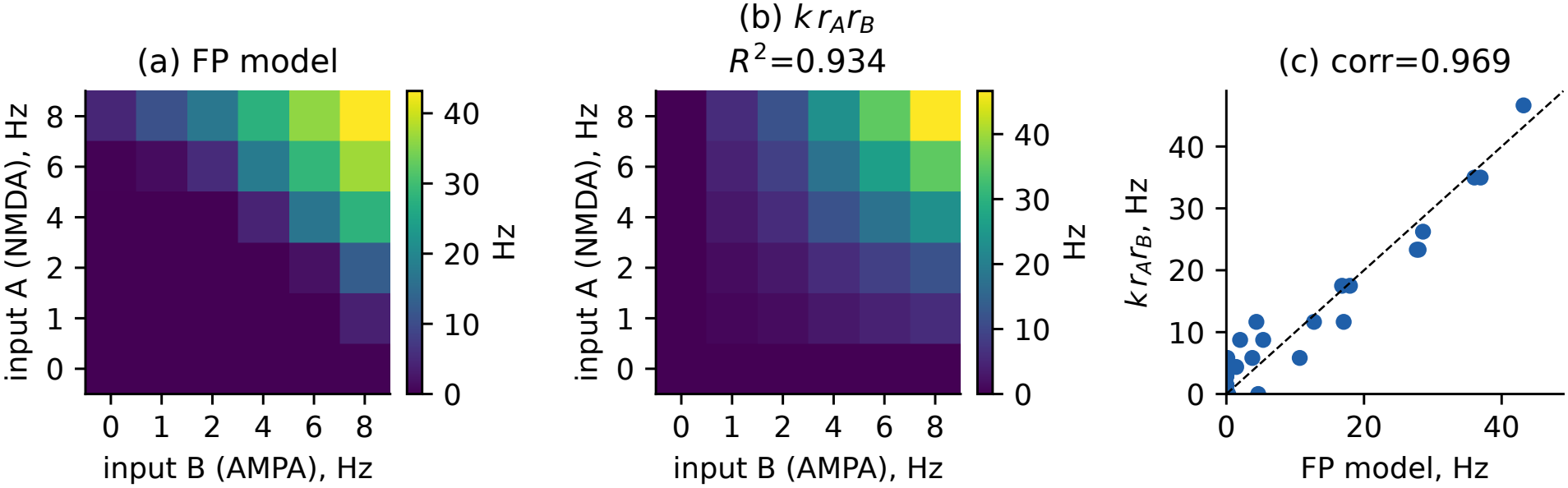
Approximate multiplicative integration of two inputs. (a) Response surface of the Fokker–Planck model. (b) Product model *k r*_*A*_*r*_*B*_. (c) Correspondence between the two (*R*^2^ = 0.934, correlation 0.969).

The response has three features expected of a multiplicative interaction. First, the baseline is small: when either input is absent the rate is close to zero (mean over the zero row and column, 0.4 Hz, versus a peak of 43 Hz). Second, a single input is ineffective on its own: input B alone produces at most 0.3 Hz, and input A alone is suppressed by the magnesium block at low rates. Third, joint stimulation is strongly supralinear relative to the sum of the separate responses: at *r*_*A*_ = *r*_*B*_ = 8 Hz the response is 43.2 Hz, compared with 4.6 + 0.3 = 4.9 Hz. This comparison alone does not distinguish multiplication from a threshold nonlinearity, because any saturating f–I curve makes *F* (*I*_*A*_ + *I*_*B*_) *> F* (*I*_*A*_) + *F* (*I*_*B*_); the controls below isolate the contribution of the voltage-dependent block.

A one-parameter product model, *r* = *k r*_*A*_*r*_*B*_, accounts for the response surface with *R*^2^ = 0.934 and correlation 0.969 (Figure 2b,c). A three-parameter saturating function of the sum fits the same matrix better (*R*^2^ = 0.986; Table 2), and a saturating product reaches *R*^2^ = 0.962. The output is therefore not an exact product: the f–I curve and synaptic saturation distort it, and a descriptive sum can mimic a product over a limited range. The product is a mechanistic approximation, not the best descriptive fit. To test whether the voltage-dependent block is nevertheless required for the interaction, we repeated the scan with [Mg] = 0, so that *B*(*V*) = 1. The product fit collapsed to *R*^2^ = 0.169, and the response became a saturating function of the sum (logistic-sum *R*^2^ = 0.61; Figure S2). A control with the block fixed at its resting value (*B* = 0.13) also produced a saturating sum (*R*^2^ = 0.985), with no voltage-dependent gain. The block is therefore necessary for the voltage-dependent component of the interaction, even though the firing rate is not an exact product of the two input rates.

**Table 2.** Descriptive models of the static response matrix. AIC, Akaike information criterion. The one-parameter product is the mechanistic approximation; the sum models are descriptive alternatives.

| Model | Parameters | *R*<sup>2</sup> | AIC |
|---|---|---|---|
| Product *k r<sub>A</sub>r<sub>B</sub>* | 1 | 0.934 | 86.4 |
| Saturating product (Hill) | 3 | 0.962 | 70.9 |
| Logistic sum | 3 | 0.982 | 43.5 |
| Hill sum | 3 | 0.986 | 35.4 |

### Averaging over the membrane-potential distribution is exact

Because the magnesium block is a nonlinear function of the membrane potential, it must be averaged over the distribution *P* (*V*) rather than evaluated at the mean potential. The Fokker–Planck formulation does this exactly (Methods). We verified that the two procedures are close in the physiological regime but not identical: the ratio ⟨*B*(*V*)⟩ */B*(⟨*V*⟩) ranged from 1.000 to 1.020 across the working range and grew with the width of *P* (*V*). More importantly, the effective current decomposes as ⟨*B*(*E* − *V*)⟩ = ⟨*B*⟩ ⟨*E* − *V*⟩ + cov(*B, E* − *V*), and the covariance term was negative and contributed at most 1.7% of the product of the means in magnitude. The interaction is therefore architectural—a product of averages—rather than a subtle statistical effect, which makes it robust to the details of the distribution.

### Multiplication on realistic trajectories

To test the mechanism on biologically plausible stimuli, we generated a 600-s foraging trajectory in a 1 × 1 m arena with ratinabox and computed the firing rates of four input populations from published tuning parameters (Methods): head direction (60 cells), egocentric centre bearing (36 cells), centre distance (1 cell), and grid cells (25 cells in three modules). We then drove the conjunctive-cell model with these inputs and compared its response with the product of the normalized marginals, *kf*_*A*_*f*_*B*_.

The model reproduced the approximate multiplicative structure for all pairings (Table 3, Figure 3): head direction × centre bearing (*R*^2^ = 0.895), centre bearing × centre distance (*R*^2^ = 0.894), and head direction × grid (*R*^2^ = 0.887), each with correlation ≈ 0.97. A triple conjunction, implemented as a cascade of two gates, reached *R*^2^ = 0.780. Baselines were low and peaks were 40–43 Hz, at the upper end of the published range.

**Table 3.** Conjunctive responses on a realistic trajectory. *R*^2^ and correlation are computed on 2-D response maps binned by the normalized inputs, relative to the product *kf*_*A*_*f*_*B*_. Peak is the maximum and baseline the median of the simulated rate over the trajectory.

| Conjunction | Peak (Hz) | Baseline (Hz) | *R*<sup>2</sup> | corr |
|---|---|---|---|---|
| HD × CB | 43.2 | 0.21 | 0.895 | 0.972 |
| CB × CD | 43.1 | 1.23 | 0.894 | 0.975 |
| HD × grid | 43.2 | 0.19 | 0.887 | 0.974 |
| HD × CB × CD (cascade) | 40.2 | 0.00 | 0.780 | 0.932 |

**Figure 3.**
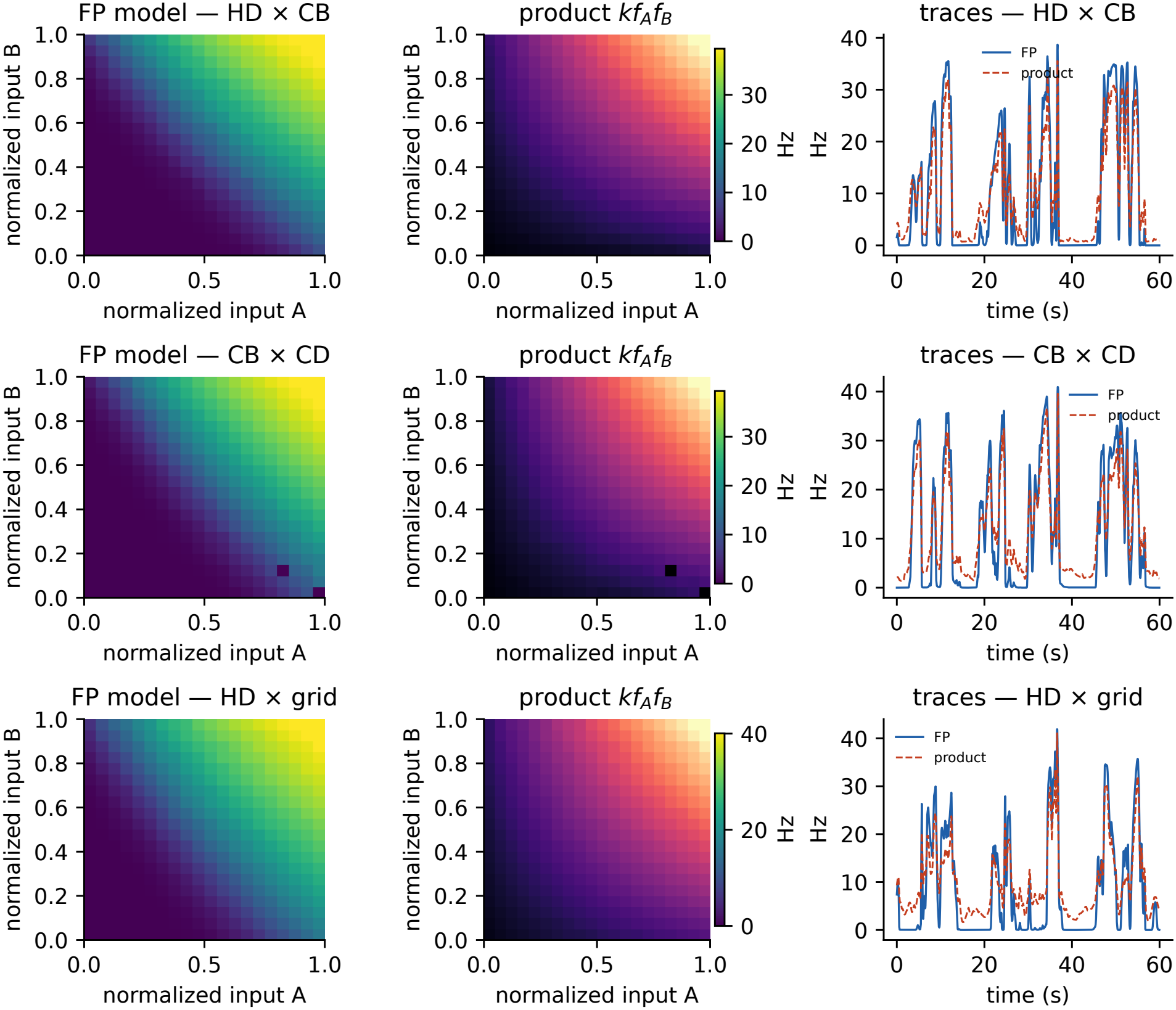
Multiplication on realistic trajectories. For each conjunction, the left panel shows the Fokker–Planck response map, the middle panel the product of the marginals, and the right panel the corresponding time series over the first 60 s (FP, solid; product, dashed). Maps are binned into 20 × 20 bins of the normalized input rates; empty bins are black.

Two controls support the interpretation. First, the inputs were nearly independent on the trajectory (mutual correlations −0.002, 0.018, and 0.007), so the agreement with a product is not an artifact of correlated stimuli. Second, the residual ∼11% is explained by the finite nonlinearity of the f–I curve and by synaptic saturation at high rates, not by the multiplicative mechanism itself.

### A known mechanism, tested against conjunctive-cell tuning

The idea that a voltage-dependent conductance can multiply inputs is not new. Mel proposed that NMDA-mediated dendritic nonlinearities could implement pattern discrimination and multiplicative interactions in cortical neurons [37, 38]; Kepecs and Raghavachari proposed that two-state membrane-potential fluctuations can gate information [30]; and Poleg-Polsky and Diamond demonstrated that NMDA receptors multiplicatively scale visual signals in retinal ganglion cells [47]. What has been missing, to our knowledge, is a quantitative test of whether this principle accounts for the conjunctive cells of the MEC, whose tuning curves have been measured. We therefore did not fit the model to the conjunctive data. Instead, we chose the input tuning parameters from the same published recordings that define each cell type and asked whether the model reproduces the metrics used to describe those cells.

Figure 4 compares the model with the experimental values. For head direction, the model half-width is 55.5° (experiment 52–58°) and the mean vector length is 0.44 (experiment 0.42 ± 0.01). For centre bearing, the half-width is 59.7° (55–65°) and the MVL is 0.51 (0.51–0.55). The centre-distance slope is 10 Hz/m, at the upper end of the published 5–10 Hz/m range; the analytic curve is linear by construction, whereas experimental fits give *R*^2^ = 0.6–0.9 because of noise and rate nonstationarity. For grid cells, the three modules have measured spacings of 0.39, 0.50, and 0.66 m (experiment 0.35–0.73 m), field areas of 442–456 cm^2^ (326–709 cm^2^), and gridness values of 0.85, 0.77, and 0.55 on a 2 × 2 m rate map. The first two are well above the 0.57 classification threshold; the third, the module with the largest spacing and fewest fields per unit area, is close to the threshold, consistent with the known difficulty of assigning grid scores to large-spacing cells in small arenas.

**Figure 4.**
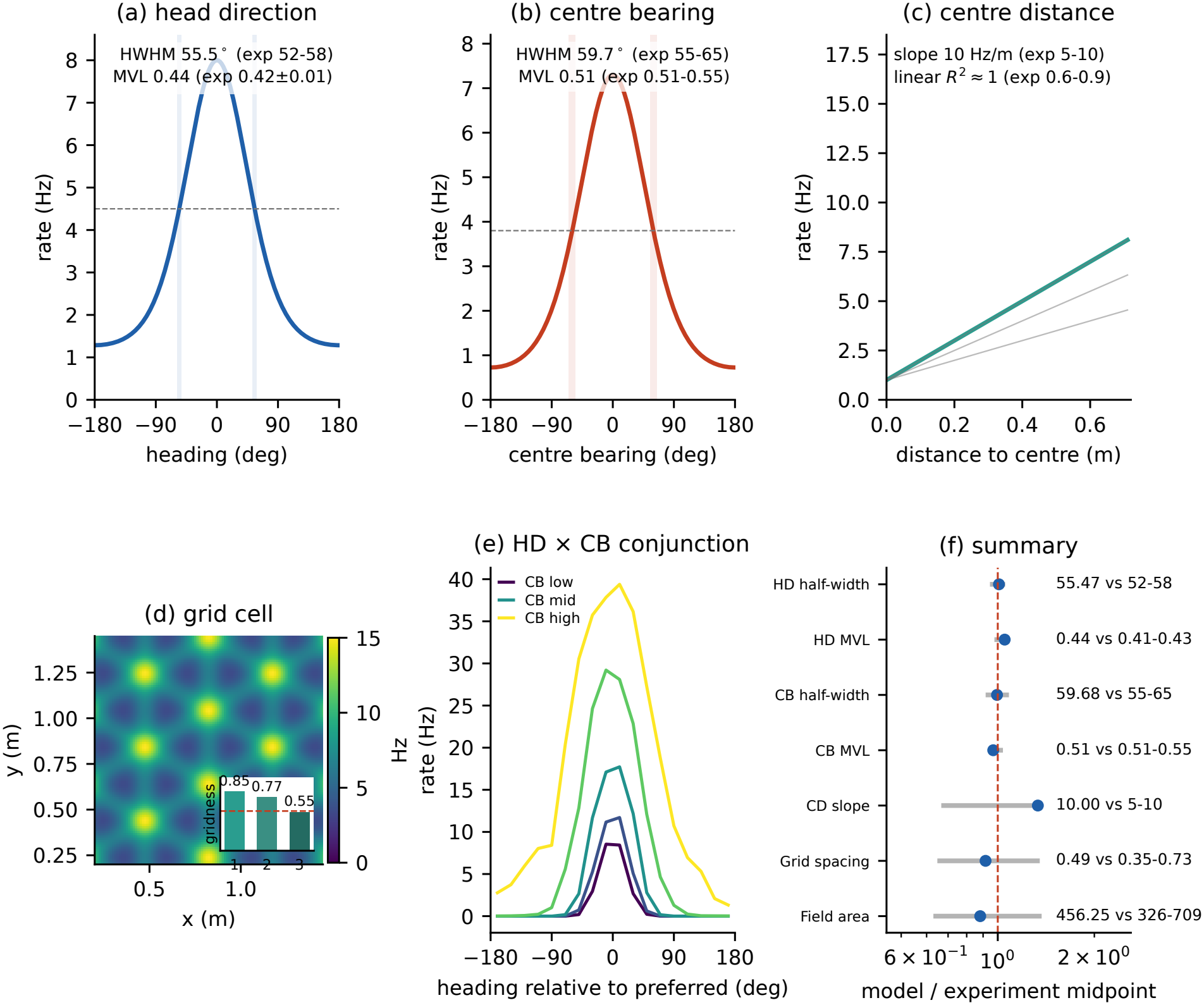
The model reproduces the tuning metrics of MEC cell types. (a) Head-direction tuning curve (model) with the experimental half-width range (52–58°; 58) and MVL (0.42 ± 0.01; 34). (b) Centre-bearing tuning curve with the experimental half-width (55–65°) and MVL (0.51–0.55; 34). (c) Centre-distance tuning curve; grey lines show the experimental slope range (5–10 Hz/m). (d) Model grid rate map for module 1 (*λ* = 0.35 m) on a 2 × 2 m arena; inset, gridness for the three modules; dashed line, classification threshold (0.57; 26). (e) HD tuning conditioned on CB quintiles for the HD × CB conjunctive cell; the amplitude grows 4.5-fold from the lowest to the highest CB quintile, matching the multiplicative scaling reported in 85/89 cells (26). (f) Model values relative to the midpoint of the published experimental ranges for seven tuning metrics; the dashed line is equality.

The conjunctive predictions are equally direct. For HD × CB, the amplitude of the HD tuning curve increased 4.5-fold from the lowest to the highest CB quintile (Figure 4e); across 144 model cell pairs the median increase was 4.2-fold, and every pair showed scaling. Hardcastle et al. reported multiplicative scaling in 85/89 (96%) of their conjunctive cells [26]. The model thus reproduces not only the existence of a conjunction but the way its components scale.

Figure 4f summarizes seven metrics as model/experiment ratios. All lie within or at the edge of the published ranges. The largest discrepancy is the HD MVL (0.44 versus 0.42), a 5% difference that is small compared with the spread across cells and studies (5th–95th percentile 0.20–0.83). The agreement is not a consequence of fitting: the same input parameters were used for all conjunctions, and the only adjusted quantity was the pathway normalization *R*^*^ (Methods).

### Both inputs may be mixed, but the interaction requires asymmetry

The minimal model assigns NMDA to input A and AMPA to input B. In reality both pathways are likely to carry both receptor types. We therefore generalized the model so that each input has an AMPA and an NMDA component and asked whether multiplication survives.

The answer is yes, but only when the two inputs differ in receptor composition. If both inputs have the same AMPA:NMDA ratio, the total conductance depends only on the sum of the two drives, so the response is a function of *r*_*A*_ + *r*_*B*_ and the product is impossible. To test this, we measured the variation of the response along antidiagonals *r*_*A*_ + *r*_*B*_ = const (coefficient of variation, CV): a purely additive system is constant along such antidiagonals, whereas a non-additive interaction is not. The diagonal CV is small but nonzero because the AMPA and NMDA open fractions saturate with different time constants.

Figure 5 and Table 4 show the result. Along the diagonal of equal compositions the CV was 0.02–0.09, i.e. the system was nearly additive. Off the diagonal the CV rose to as much as 0.55, indicating a strong non-additive interaction. The interaction was maximal when one input was predominantly AMPA (the linear gate) and the other predominantly NMDA (the voltage-dependent signal). The asymmetry requirement was not stringent: adding a small AMPA component to the signal (10% of its conductance) left the interaction essentially intact (CV 0.50), whereas adding NMDA to the gate degraded it more readily (CV 0.35 at 25% and 0.12 at 75%), consistent with the gate needing to remain linear.

**Table 4.** Interaction between two mixed inputs. Entries are the coefficient of variation of the response along *r*_*A*_ + *r*_*B*_ = const for different NMDA fractions in inputs A and B (0 = pure AMPA, 1 = pure NMDA). The diagonal (equal composition) is nearly additive; the off-diagonal (different composition) shows a strong non-additive interaction.

|  | NMDA fraction, input B |  |  |  |  |
| NMDA fraction, input A | 0.00 | 0.25 | 0.50 | 0.75 | 1.00 |
|---|---|---|---|---|---|
| 0.00 | 0.02 | 0.48 | 0.55 | 0.52 | 0.48 |
| 0.25 | 0.48 | 0.09 | 0.27 | 0.35 | 0.35 |
| 0.50 | 0.55 | 0.27 | 0.07 | 0.18 | 0.23 |
| 0.75 | 0.52 | 0.35 | 0.18 | 0.06 | 0.12 |
| 1.00 | 0.48 | 0.35 | 0.23 | 0.12 | 0.05 |

**Figure 5.**
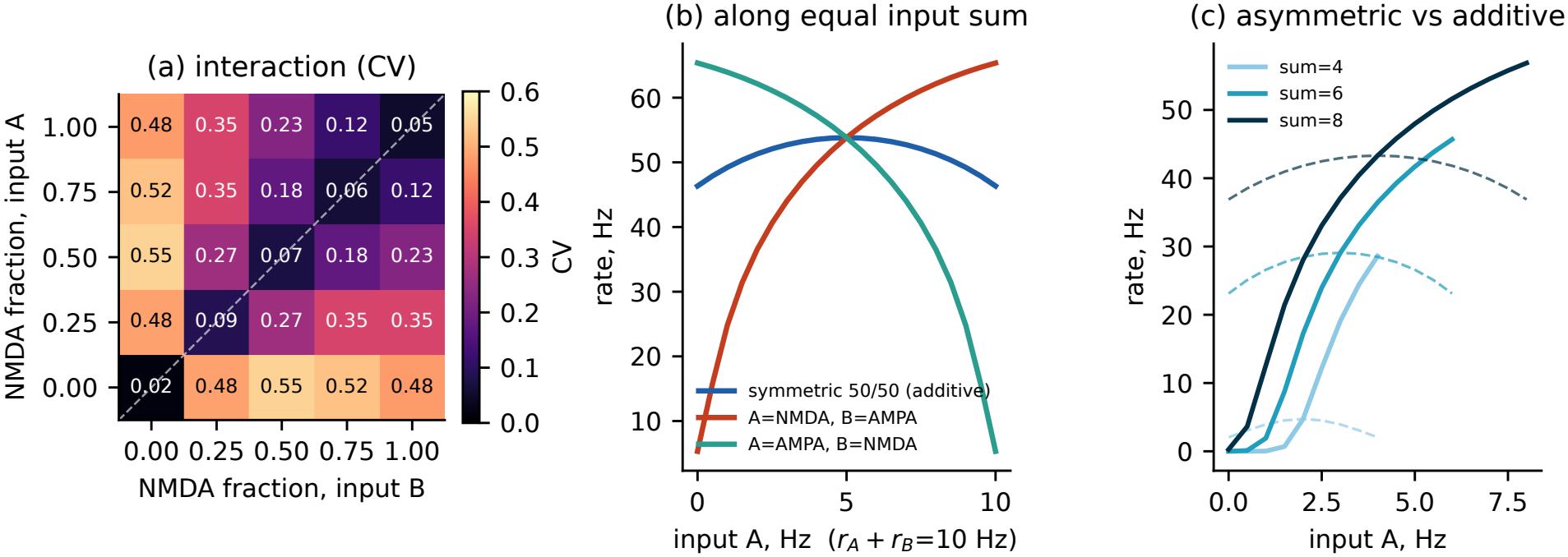
A strong interaction requires asymmetric receptor composition. (a) Interaction (CV along *r*_*A*_ + *r*_*B*_ = const) as a function of the NMDA fraction in each input; the diagonal is nearly additive, the off-diagonal shows a strong interaction. (b) Response along a fixed input sum: a symmetric composition is weakly curved, whereas asymmetric compositions vary strongly. (c) The same contrast across several input sums (solid, asymmetric; dashed, symmetric).

### Regime of validity

The mechanism operates under two conditions. First, the inputs must remain subthreshold: if input B alone drives the cell above threshold, the response saturates on B and the conjunction degenerates into a sum. In the working regime this condition is well satisfied (input B alone *<* 0.3 Hz at a peak of 43 Hz). Second, the stimulus must vary slowly compared with the membrane and NMDA time constants, max(*τ*_*m*_, *τ*_NMDA_) ≈50 ms, because the synaptic open fractions are evaluated at steady state. For a receptive field of ∼10 cm and running speeds of 0.1–0.5 m/s, the stimulus time scale is 0.2–1 s, 4–20 times larger than 50 ms.

We verified these conditions. The stationary Fokker–Planck solution agrees with the analytic solution for the leaky integrate-and-fire neuron to within 0.1% over the full range 0–64 Hz (Figure 6a). Across the physiological range of running speeds, the quality of the approximate product remained high: *R*^2^ was 0.891, 0.880, and 0.869 for head-direction×centre-bearing at 0.1, 0.25, and 0.5 m/s, respectively, with similar values for the other conjunctions (0.88, 0.86, and 0.83 for centre-bearing×centre-distance; 0.88, 0.87, and 0.86 for head-direction×grid; Figure 6b).

**Figure 6.**
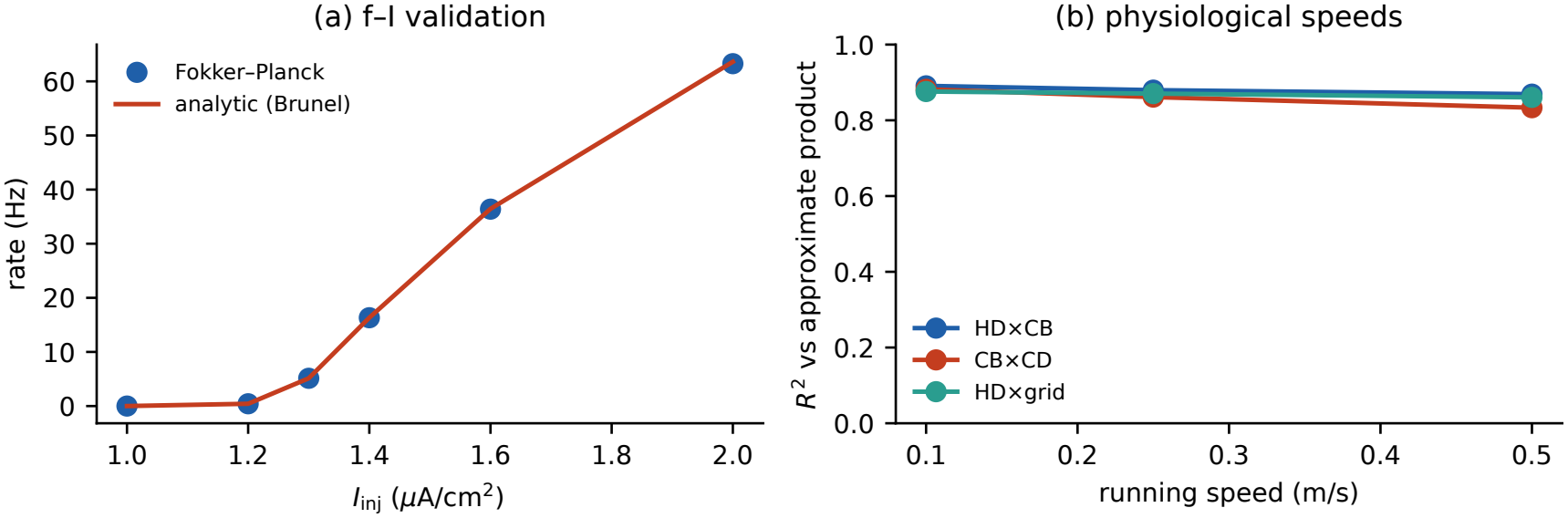
Validation and robustness. (a) Steady-state f–I curve of the Fokker–Planck model (points) and the analytic solution for the leaky integrate-and-fire neuron (line); the validation uses *σ*_*I*_ = 0.4 *µ*A ms^1*/*2^*/*cm^2^. (b) Quality of the approximate product across the physiological range of running speeds.

## 3 Discussion

The mechanism analysed here is minimal: it requires no dedicated multiplier or coincidence-detector circuit. Input B, arriving through AMPA receptors, depolarizes the cell; input A, arriving through NMDA receptors, opens a channel whose conductance is scaled by the voltage-dependent Mg^2+^ block *B*(*V*) [29, 35, 40]. Within the subthreshold window between rest and threshold, the effective NMDA current per unit presynaptic drive, *G*(*V*) = *g*_NMDA_*B*(*V*)(*E* − *V*), is approximately linear in *V* (Fig. 1d), so the gain of A is proportional to the depolarization produced by B. Firing rate is a monotone readout of the current, and over the operating range the product captures most of the variance and reproduces the supralinearity (*R*^2^ = 0.93 for the static matrix and *R*^2^ ≈ 0.89 for the trajectory maps; *R*^2^ = 0.78 for the triple conjunction), although a three-parameter saturating sum fits the static output better (Table 2); the product is an approximation shaped by the f–I nonlinearity. The ingredients are canonical, and the operation itself has been proposed before. What is new here is the quantitative test against identified conjunctive cells. In this sense the model turns a familiar biophysical property into an arithmetic operation of the kind individual neurons are known to perform [61].

NMDA-based multiplication is not a new idea. Mel proposed, in compartmental models, that NMDA-rich dendrites can implement an approximate sum-of-products operation and support pattern discrimination [37, 38]; Kepecs and Raghavachari proposed that an NMDA-rich pathway can gate an AMPA-rich pathway and multiplicatively increase its gain [30]; and Poleg-Polsky and Diamond demonstrated NMDAR-dependent multiplicative scaling in retinal ganglion cells [47]. What these studies did not establish is whether the operation quantitatively accounts for the tuning of identified MEC conjunctive cells. That is the question addressed here.

This account connects directly to the experimental literature on conjunctive cells. Grid×head-direction cells were described in deep MEC [58], and grid cells are also found in pre- and parasubiculum, where they intermingle with head-direction cells [4]. More recently, egocentric centre-bearing and centre-distance cells were found in deep MEC alongside allocentric representations [34]; unbiased analyses have emphasized mixed selectivity and heterogeneity in superficial MEC [26], and nongrid spatial cells with complementary coding of environmental features [16]. The product description approximately captures their joint modulation without assigning a separate molecular identity to each conjunction: in principle, the same mechanism, with different conductance ratios and with either input serving as the gate, can generate HD×CB, CB×CD and HD×grid responses. The model reproduces the measured half-widths, mean vector lengths, gridness, and multiplicative scaling of these cell types (Fig. 4), so the connection is quantitative rather than only qualitative. The enrichment of conjunctive cells in deep layers [34, 58] is consistent with convergence of multiple afferents onto the same dendritic tree, although the present model does not include laminar geometry. Theta data provide a further constraint: Long et al. found that only 4.8% of pure centre-bearing cells and 7.9% of centre-bearing×head-direction cells were theta-rhythmic, compared with 19.6% of head-direction cells and 44.8% of grid cells [34]. A rate-based, low-pass gate with *τ*_*m*_ = 10 ms operates on the slow envelope of the input and does not require theta rhythmicity, making it well suited to egocentric conjunctions, which encode information mainly in firing rate. Grid-based conjunctions may inherit theta from their grid inputs [10, 15, 52], and the weaker theta modulation of pre- and parasubicular grid cells [4] is consistent with theta being a property of particular input pathways rather than a requirement for conjunction.

A prominent class of alternative mechanisms is dendritic [33]. NMDA spikes in basal and tuft dendrites [32, 42, 59], clustered synaptic input [48], dendritic plateau potentials [3], and active dendritic integration in MEC neurons [60] can all produce supralinear, conjunctive responses; in human dendrites, graded calcium action potentials can implement a linearly non-separable operation [24]. These mechanisms are branch-local and thresholded: they detect coincident input within a dendritic compartment and convert it into a regenerative event, as in two-layer models where dendritic subunits act as thresholded summing units [45]. Mel’s cluster-sensitive dendrites [37, 38] are the historical precursor: there the multiplication is a sum of products over dendritic clusters and often requires clustered synapses or regenerative events. Our mechanism uses the same NMDA receptor but keeps it in the graded, subthreshold regime, where the conductance is a continuous function of voltage rather than an all-or-none event; the nonlinear element is the receptor itself rather than a regenerative spike. It therefore requires neither clustered synapses nor dendritic spikes, and produces a product over a continuous range of input rates. The two regimes are complementary: dendritic spikes could sharpen or amplify the gate, and a cell could use both. But if regenerative events are recruited, the product regime should break; the model’s requirement of a subthreshold operating window is a testable prediction, not an assumption about all MEC neurons.

Other mechanisms can be distinguished. Balanced background synaptic input produces a divisive gain modulation [13], and shunting inhibition can divide the firing rate only when synaptic noise and dendritic saturation are present [28, 50]; active dendritic conductances can also produce a multiplicative gain through a depolarizing afterpotential [36], but that gain is set by a spike-dependent afterpotential rather than by a graded sensory input. Here B is a specific sensory input rather than background, and the voltage dependence of the NMDA conductance converts depolarization into a multiplicative gain rather than a divisive one. Divisive normalization [12] is a population-level operation that normalizes a neuron by the pooled activity of its neighbours; it can produce multiplicative-like interactions, but its signature is a dependence on total population drive, not a product of two identified inputs. Mixed selectivity [20, 54] is a representational description: random recurrent networks readily produce high-dimensional mixed responses, whereas the present mechanism imposes a low-rank, interpretable structure. Oscillatory interference models generate grid periodicity from theta phase [8, 9, 27], and continuous attractor models generate it from recurrent dynamics [7]; both are compatible with our mechanism, which acts downstream of the grid input and addresses conjunction rather than the origin of grid periodicity. Kepecs and Raghavachari’s two-state model [30] is closer: an NMDA-rich pathway gates an AMPA-rich pathway and multiplicatively scales its input–output curve, but the multiplication is conditional on an up-state threshold, and their fit subtracts a threshold from the NMDA rate. Our gate is graded and subthreshold, with no threshold subtraction. Poleg-Polsky and Diamond’s retinal mechanism [47] uses NMDAR voltage dependence plus directionally tuned inhibition to scale one synaptic signal; it is a proportional gain, not a product of two independent sensory inputs. Our mechanism uses receptor-composition asymmetry to generate a multiplicative interaction. What our account adds is a cell-autonomous, graded gain control of one identified input by another, requiring no separate inhibitory pool, network architecture, or theta oscillation.

The most distinctive prediction is asymmetry. If both inputs have the same AMPA:NMDA ratio, the total conductance depends only on the weighted sum of the receptor-specific drives, and the response is nearly additive by symmetry; a function of the exact sum cannot be a product of the individual drives. A product requires that the two inputs differ in composition. In our scans, matched compositions gave interaction CVs of 0.02–0.09 (the residual reflects synaptic saturation and the different AMPA/NMDA time constants), whereas strongly asymmetric pairs gave values up to 0.55. Both inputs may carry both components, but the gate must remain predominantly linear: a small AMPA component in the signal preserves the interaction, whereas NMDA in the gate degrades it. This is physiologically plausible because NMDA receptor subunit composition, and the AMPA:NMDA ratio, vary across layers, cell types and afferent pathways [11, 39, 41, 43]; in CA1 pyramidal cells, two afferents onto the same neuron differ in their AMPA:NMDA ratio [41]. It is also directly testable: voltage-clamp recordings of identified afferents in acute slices could compare the AMPA:NMDA ratios of the two inputs to a conjunctive cell. Equal ratios would predict additivity; different ratios would predict a multiplicative interaction.

Further predictions follow. Blocking NMDA receptors with APV should selectively abolish the interaction term—the supra-additivity—while leaving any AMPA-mediated additive response; the appropriate comparison is the interaction contrast, not the absolute firing rate. Hyperpolarizing the cell, or raising extracellular Mg^2+^, should reduce the gain of the gated input and weaken the conjunction, whereas depolarization should strengthen it until the cell leaves the subthreshold window. Dynamic clamp [51] offers a direct causal test: injecting a synthetic voltage-dependent conductance with the same *B*(*V*) into a cell receiving the A input should create a product, and voltage-clamping the cell at a fixed potential should linearize the response. Finally, the gate is quasi-static, so conjunction should degrade when stimuli change on the order of *τ*_*m*_ ≈ 10 ms. This is far shorter than the timescale of theta (125 ms) and of normal rodent locomotion, where grid fields are traversed over hundreds of milliseconds; fast virtual environments or abruptly switched stimuli could probe the boundary, but degradation there reflects the membrane time constant rather than a failure of the mechanism.

The model has limitations. It is a single-population Fokker–Planck reduction with prescribed external inputs; it contains no recurrent excitatory–inhibitory network, no theta modulation, no laminar or dendritic geometry, and one unit per input population. The trajectory is generated by a random-foraging model rather than taken from experimental recordings. The synaptic conductances are calibrated by scanning rather than by fitting to a particular cell, and the steady-state open fractions omit the dynamics of NMDA rise and decay, desensitization, and short-term plasticity [67]; the noise is Gaussian and white. The fit also depends on the NMDA synaptic time constant: reducing *τ*_NMDA_ from 50 to 20 ms lowers the static product *R*^2^ from 0.93 to 0.69, so the 50 ms value is part of the mechanism rather than a passive parameter. The residual ∼11% of variance in the trajectory maps is attributable in part to the nonlinear f–I relation and to saturation of the synaptic drives, and in part possibly to mechanisms not included here. A descriptive saturating-sum model fits the static output better than the one-parameter product; the product is therefore an approximation, and the model’s claim is that the voltage-dependent block generates a multiplicative component of the gain, not that the output is an exact product. The model is a quantitative proof of principle: it shows that a canonical conductance can implement a product with the parameters that describe MEC cells, not that it is the only or the dominant mechanism in vivo, and the structure of the response rather than its absolute scale is the prediction. Extensions to balanced recurrent networks [6, 53, 68], to theta-modulated inputs, and to spatially extended dendrites are natural next steps.

Multiplication need not be a special circuit motif. Any two inputs that engage conductances with different voltage dependence can be combined multiplicatively; NMDA/AMPA is one instantiation, but Ca^2+^-permeable AMPA receptors, HCN channels and voltage-gated calcium channels could play similar roles. This provides a cellular substrate for multiplicative gain fields in parietal cortex [49, 56, 71], for the multiplication of tuning curves in multisensory and cue-integration problems [14, 44], and for conjunctive feature selectivity in the hippocampus [3]. It also suggests that mixed selectivity need not be high-dimensional: a low-rank product can be both computationally powerful and mechanistically transparent. Because the gate depends on NMDA receptor subunit composition and on Mg^2+^ block, it is sensitive to neuromodulation, pH and disease-related changes in NMDA receptor function; whether such changes alter conjunctive coding in vivo is an open and testable question. The general lesson is that a biophysical detail—the voltage dependence of a synaptic conductance—can be the arithmetic of a cortical computation.

## 4 Methods

### Neuron model and synaptic currents

We consider a population of identical leaky integrate-and-fire (LIF) neurons [23] with membrane potential *V*. The membrane dynamics are

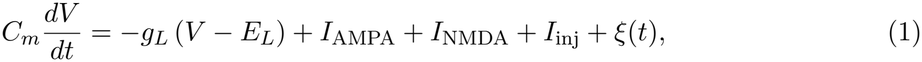

where *ξ*(*t*) is Gaussian white noise with intensity *σ*_*I*_. When *V* reaches the threshold *V*_th_, the neuron emits a spike, *V* is reset to *V*_reset_, and the membrane is held at *V*_reset_ for a refractory period *τ*_rp_. The parameters used below are *C*_*m*_ = 1 *µ*F*/*cm^2^, *g*_*L*_ = 0.1 mS*/*cm^2^, *E*_*L*_ = *V*_reset_ = − 60 mV, *V*_th_ = −45 mV, and *τ*_rp_ = 2 ms; currents are in *µ*A*/*cm^2^ and conductances in mS*/*cm^2^. The synaptic currents are conductance-based,

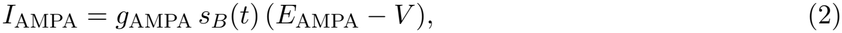

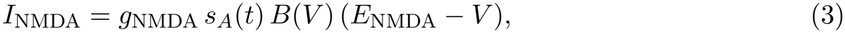

with the magnesium block of the NMDA receptor [29]

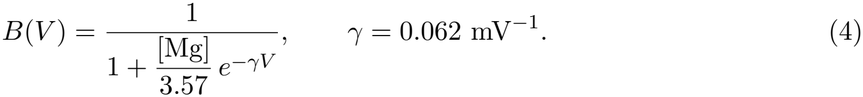

Here *s*_*A*_ and *s*_*B*_ ∈ [0, 1) are the fractions of open channels of the two input pathways, and *g*_AMPA_, *g*_NMDA_ are effective pathway conductances (conductance per unit presynaptic drive), which subsume the number of synapses of each pathway. Equation (4) is written in absolute millivolts, so no frame conversion is required.

### Synaptic kinetics

For a constant presynaptic rate *r*_*X*_, the open fraction relaxes to

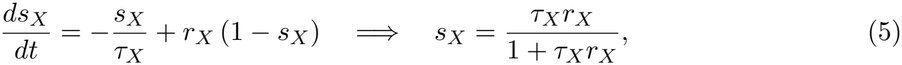

with *τ*_AMPA_ = 2 ms and *τ*_NMDA_ = 50 ms [67]. AMPA therefore follows the input rate almost linearly up to hundreds of hertz, whereas NMDA summates inputs already at ∼20 Hz.

### Fokker–Planck equation

Because the drift depends nonlinearly on *V* (through *B*(*V*) and the driving forces), we solve the Fokker–Planck equation for the full membrane-potential distribution *P* (*V, t*) rather than a mean-field approximation [6]:

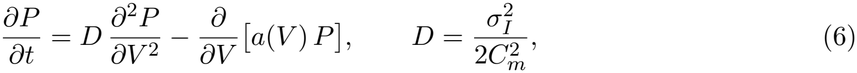

with the Itô convention 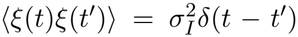. In these units *σ*_*I*_ has units *µ*A ms^1*/*2^*/*cm^2^; the stationary standard deviation of the membrane potential is 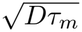 (0.67 mV for the model parameters), whereas the standard analytic LIF formula uses the noise parameter 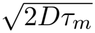. The drift is

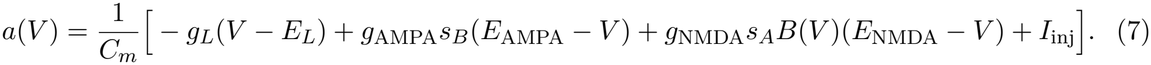

The domain is [*V*_reset_, *V*_th_]; a neuron does not fall below its reset potential. At the threshold the density is absorbing,

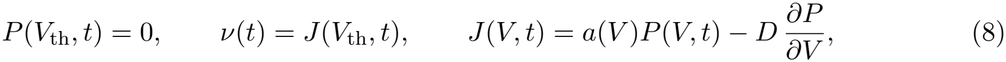

so the firing rate is the probability current through the threshold. The absorbed probability is reinjected at *V*_reset_ after the refractory period; the lower boundary is therefore a reinjection boundary, not a reflecting one:

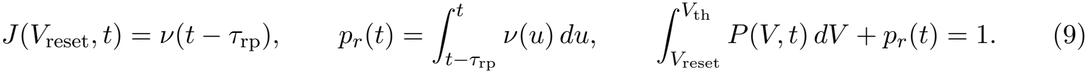

Here *p*_*r*_(*t*) is the probability mass in the refractory state. In the stationary state the current is constant across the domain, *J* (*V*) = *ν*, which yields the first integral used below.

This formulation evaluates the voltage-dependent conductance exactly over the distribution,

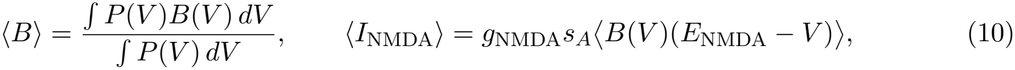

without assuming that the block can be evaluated at the mean potential.

### Stationary solution and numerical scheme

The stationary equation 0 = *DP* ^*′′*^ − (*aP*)^*′*^ integrates once to *J* = *aP* − *DP* ^*′*^ = *ν* = const. With *P* (*V*_th_) = 0,

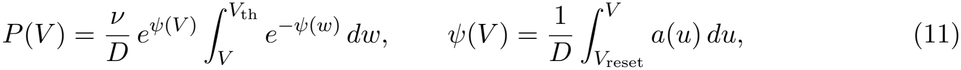

and the normalization ∫ *P dV* + *ντ*_rp_ = 1 gives *ν* = 1*/*(*K* + *τ*_rp_) with *K* = ∫ *P dV/ν*. Because *ψ* can reach several hundred, the tail integral is evaluated in log space with trapezoidal quadrature and the normalization as a Riemann sum; this is numerically stable for a non-monotone drift and avoids overflow of *e*^*ψ*^.

For time-dependent inputs we use a fully implicit upwind finite-volume scheme,

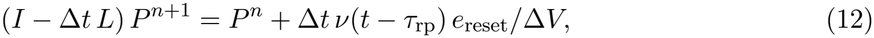

where *L* is the upwind advection–diffusion operator and *e*_reset_ is the indicator vector of the reset grid point. The synaptic open fractions *s*_*X*_ are integrated with the same time step, so the solver tests both the membrane and the synaptic quasi-static approximations. The matrix *I* − Δ*tL* is an M-matrix, so the scheme is unconditionally stable and conserves mass and positivity for any time step. We verified that the stationary solver agrees with the analytic solution for the pure LIF neuron to within 0.1% over 0–64 Hz, and that the dynamic solver converges to the stationary one for time steps below 1–2 ms at rates above ∼1 Hz; at very low rates the absolute error is small but the relative error can be larger.

### Tuning-curve models of input and conjunctive cells

Let **x**(*t*) = (*x, y*) be the position in an *L* × *L* arena, *ψ*(*t*) the head direction, and **c** = (*L/*2, *L/*2) the arena centre. The egocentric bearing *φ* and the centre distance *d* are

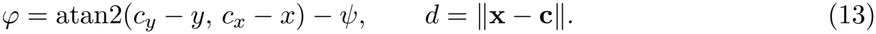

Head-direction, centre-bearing, centre-distance, and grid cells were modeled by the following tuning curves (Supplementary Figure S1):

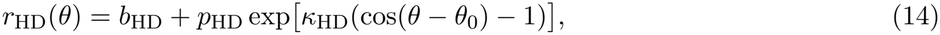

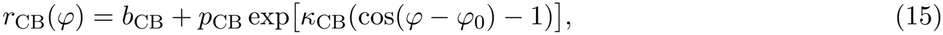

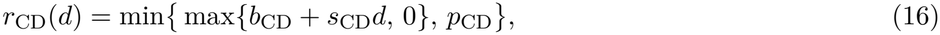

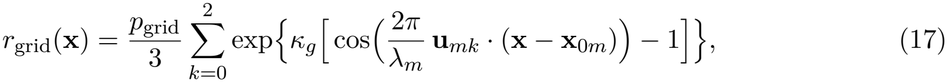

where *θ*_0_ and *φ*_0_ are preferred directions, and for grid module *m* the lattice wavelength is *λ*_*m*_, the orientation is Ω_*m*_, the phase is **x**_0*m*_, and **u**_*mk*_ = (cos(Ω_*m*_ + *kπ/*3), sin(Ω_*m*_ + *kπ/*3)) for *k* = 0, 1, 2. The nearest-field spacing of the resulting hexagonal lattice is 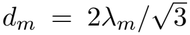. Equation (17) is the mean of three von Mises components, which gives a hexagonal rate map with smoothly varying fields; the field radius is controlled by *κ*_*g*_ and was calibrated to 12 cm. The parameters (Table 5) were chosen to match published recordings [16, 26, 34, 58]: *b*_HD_ = 1.0 Hz, *p*_HD_ = 7.0 Hz, *κ*_HD_ = 1.6 (half-width 55°, MVL 0.44); *b*_CB_ = 0.3 Hz, *p*_CB_ = 7.0 Hz, *κ*_CB_ = 1.4 (half-width 60°); *b*_CD_ = 1.0 Hz, *s*_CD_ = 10 Hz*/*m, *p*_CD_ = 18 Hz; and three grid modules with *λ*_*m*_ = 0.35, 0.45, 0.60 m, Ω_*m*_ = 0°, 15°, 30°, and *κ*_*g*_ = 0.98, 1.47, 2.45 (measured spacings 0.39, 0.50, and 0.66 m). Each population contained 60 HD, 36 CB, one CD, and 25 grid cells (9, 8, and 8 cells in the three modules), with preferred directions and grid phases distributed uniformly (grid-phase seed 20241205). Unless stated otherwise, the first unit of each population was used in the trajectory simulations; the choice is not critical, because across 30 HD × CB unit pairs the product-fit *R*^2^ ranged from 0.891 to 0.900 (mean 0.895).

**Table 5.** Input tuning-curve parameters. Equations (14)–(17); the number of cells in each population is given in parentheses. Grid metrics were computed from the spatial autocorrelation on a 2 × 2 m rate map.

| Population | Tuning curve | Parameters | Derived metrics |
|---|---|---|---|
| HD (60) | von Mises | *b* = 1.0 Hz, *p* = 7.0 Hz, *κ* = 1.6 | HWHM 55.5°, MVL 0.44 |
| CB (36) | von Mises | *b* = 0.3 Hz, *p* = 7.0 Hz, *κ* = 1.4 | HWHM 59.7°, MVL 0.51 |
| CD (1) | rectified linear | *b* = 1.0 Hz, *s* = 10 Hz/m, cap 18 Hz | slope 10 Hz/m |
| Grid 1 (9) | 3×von Mises | *λ* = 0.35 m, Ω = 0°, *κ<sub>g</sub>* = 0.98 | spacing 0.39 m, area 456 cm<sup>2</sup>, gridness 0.85 |
| Grid 2 (8) | 3×von Mises | *λ* = 0.45 m, Ω = 15°, *κ<sub>g</sub>* = 1.47 | spacing 0.50 m, area 444 cm<sup>2</sup>, gridness 0.77 |
| Grid 3 (8) | 3×von Mises | *λ* = 0.60 m, Ω = 30°, *κ<sub>g</sub>* = 2.45 | spacing 0.66 m, area 442 cm<sup>2</sup>, gridness 0.55 |

The conjunctive response was approximated by the product of the normalized marginals,

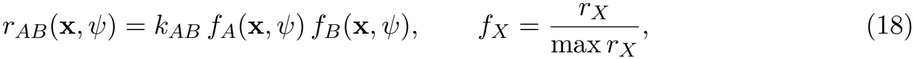

and the triple conjunction by *r*_*ABC*_ = *k*_*ABC*_*f*_*A*_*f*_*B*_*f*_*C*_. The same form was used for HD × CB, CB × CD, and HD × grid; the fitted scale *k* and the goodness of fit are reported in Table 6. For the mechanistic model, *r*_*AB*_ is not imposed: it is the output of the Fokker–Planck equation driven by the two input rates, and Eq. (18) is the product approximation against which that output is tested.

**Table 6.**
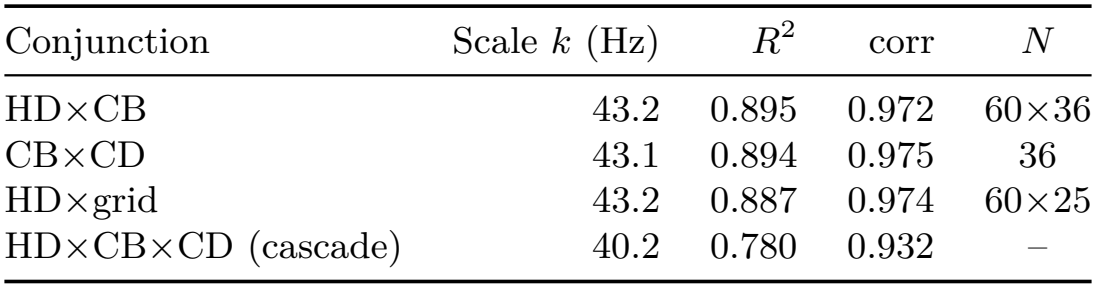
Conjunctive product fits. The product approximation (Eq. 18) fitted to the Fokker–Planck responses on the trajectory.

| Conjunction | Scale *k* (Hz) | *R*<sup>2</sup> | corr | *N* |
|---|---|---|---|---|
| HD×CB | 43.2 | 0.895 | 0.972 | 60×36 |
| CB×CD | 43.1 | 0.894 | 0.975 | 36 |
| HD×grid | 43.2 | 0.887 | 0.974 | 60×25 |
| HD×CB×CD (cascade) | 40.2 | 0.780 | 0.932 | – |

### Trajectory generation

Foraging trajectories were generated with ratinabox [22] in a 1 × 1 m arena (600 s, integration step 10 ms, seed 0). The resulting path was 58.3 m long at a mean speed of 0.097 m/s, with 98% coverage of the arena (20 × 20 grid). Head direction was taken from the ratinabox head-direction signal (a smoothed unit vector). To test robustness across running speeds, the same path was re-sampled by arc length at 0.1, 0.25, and 0.5 m/s, which preserves the geometry and changes only the time scale; at 0.5 m/s the same 58.3 m path lasts 116.6 s. After re-sampling, heading was taken as the local direction of motion.

### Conjunctive-cell model and pathway normalization

The conjunctive cell was modeled as a single LIF population with input A through NMDA and input B through AMPA (Eqs. 1–4). The parameters were *g*_AMPA_ = 0.5 mS*/*cm^2^, *g*_NMDA_ = 0.2 mS*/*cm^2^, *I*_inj_ = 0.9 *µ*A*/*cm^2^, and *σ*_*I*_ = 0.30 *µ*A*/*cm^2^. Because different input populations have different peak rates (7–18 Hz), each pathway was scaled to a common working peak of *R*^*^ = 8 Hz. This rate scaling is a convenient way to map different populations onto a common working range; because the synaptic open fraction saturates, it is not exactly equivalent to a change in synaptic density, but it preserves the tuning shape of the input rates and allows the same (*g*_AMPA_, *g*_NMDA_) to describe any pair of inputs. Triple conjunctions were implemented as a cascade of two gates: the output of the first conjunctive cell served as the NMDA input of the second.

### Dual-receptor model

To ask whether both inputs may carry both receptor types, we generalized the model so that input *i* ∈ {*A, B*} has AMPA and NMDA components:

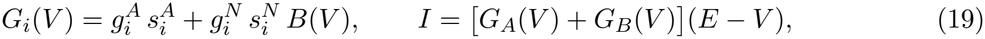

where 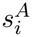 and 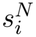 are the open fractions for the AMPA and NMDA components of input *i*, and *E* = *E*_AMPA_ = *E*_NMDA_ = 0 mV. The total conductance of each input was fixed at 0.5 mS*/*cm^2^ and split between the two receptor types. Because the two inputs together can carry up to 1.0 mS*/*cm^2^, the absolute rates in this scan are higher than in the minimal model; the comparison is about the interaction, not the absolute scale.

### Metrics

Multiplicative structure was quantified on 2-D response maps binned by the normalized inputs. We report the coefficient of determination *R*^2^ of a scalar multiple of the product *kf*_*A*_*f*_*B*_ (no intercept) and the Pearson correlation. For the dual-receptor scans we also report the mean coefficient of variation (CV) of the response along antidiagonals *r*_*A*_ + *r*_*B*_ = const. The diagonal CV is small but not zero because the AMPA and NMDA open fractions saturate with different time constants; the test therefore measures the strength of the non-additive interaction rather than proving an exact product.

### Parameters

The membrane, synaptic, and input parameters are summarized in Table 7.

**Table 7.** Model parameters.

| Group | Parameter | Value |
|---|---|---|
| Membrane | *C<sub>m</sub>* | 1 *μ*F/cm<sup>2</sup> |
|  | *g<sub>L</sub>* | 0.1 mS/cm<sup>2</sup> (*τ<sub>m</sub>* = 10 ms) |
|  | *E<sub>L</sub>*, *V*<sub>reset</sub> | −60 mV |
|  | *V*<sub>th</sub> | −45 mV |
|  | *τ*<sub>rp</sub> | 2 ms |
| Synapses | *E*<sub>AMPA</sub>, *E*<sub>NMDA</sub> | 0 mV |
|  | *τ*<sub>AMPA</sub>, *τ*<sub>NMDA</sub> | 2, 50 ms |
|  | *g*<sub>AMPA</sub>, *g*<sub>NMDA</sub> | 0.5, 0.2 mS/cm<sup>2</sup> |
| Mg block | [Mg], *γ* | 1 mM, 0.062 mV<sup>−1</sup> |
| Noise | *σ<sub>I</sub>* | 0.30 *μ*A ms<sup>1/2</sup>/cm<sup>2</sup> |
| Drive | *I*<sub>inj</sub> | 0.9 *μ*A/cm<sup>2</sup> |
| Grid | Δ*V*, domain | 0.02 mV, [−60, −45] mV |
| Inputs | HD / CB / CD / grid | 60 / 36 / 1 / 25 cells |
|  | peaks (HD/CB/grid) | 8.0 / 7.3 / 15 Hz |
|  | CD slope | 10 Hz/m |
|  | pathway normalization *R*<sup>\*</sup> | 8 Hz |

## Supplementary Figures

**Figure S1.**
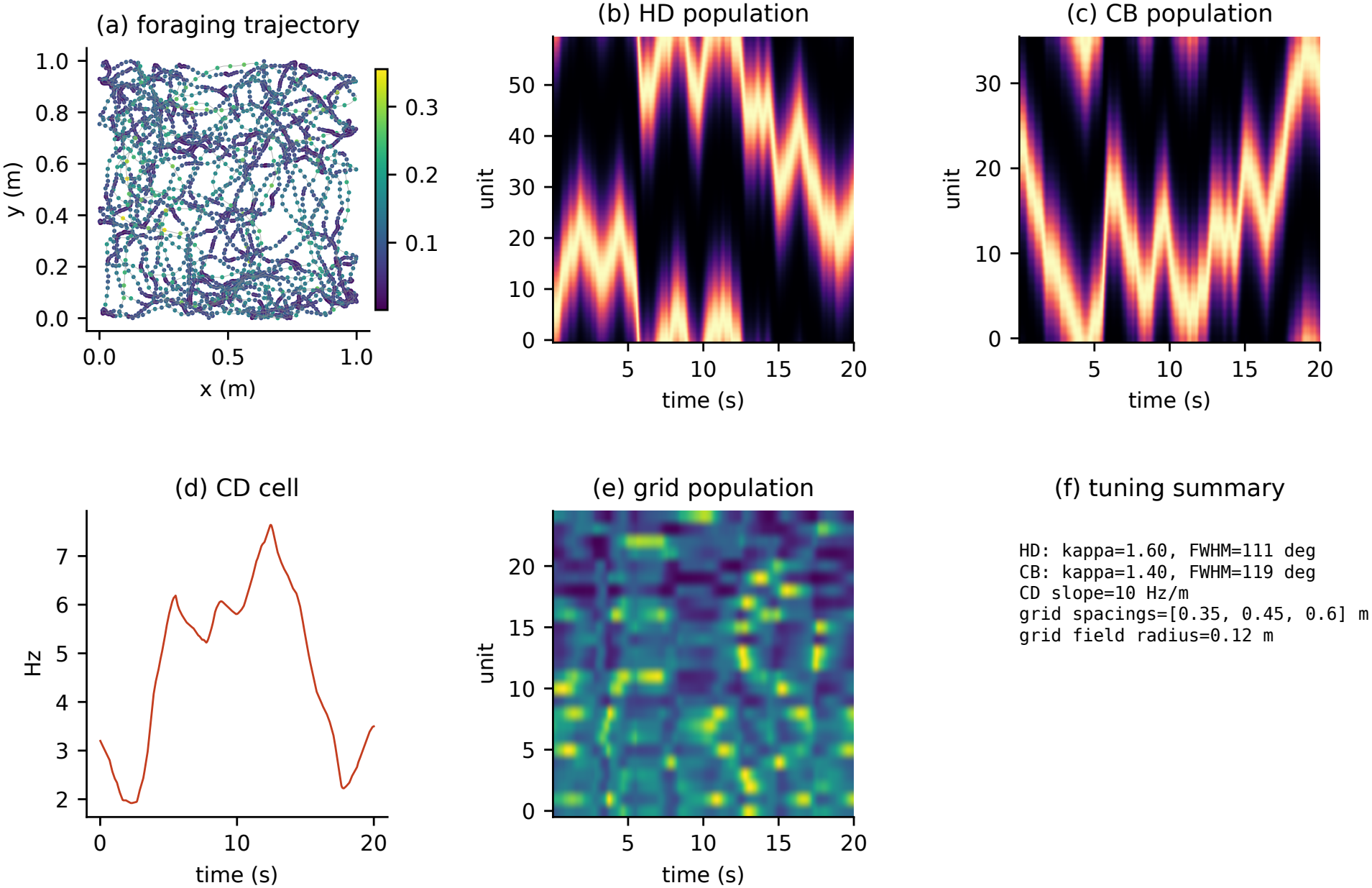
Input populations and trajectory. (a) Foraging trajectory coloured by speed. (b) Head-direction population. (c) Centre-bearing population. (d) Centre-distance cell. (e) Grid population. (f) Summary of tuning parameters.

**Figure S2.**
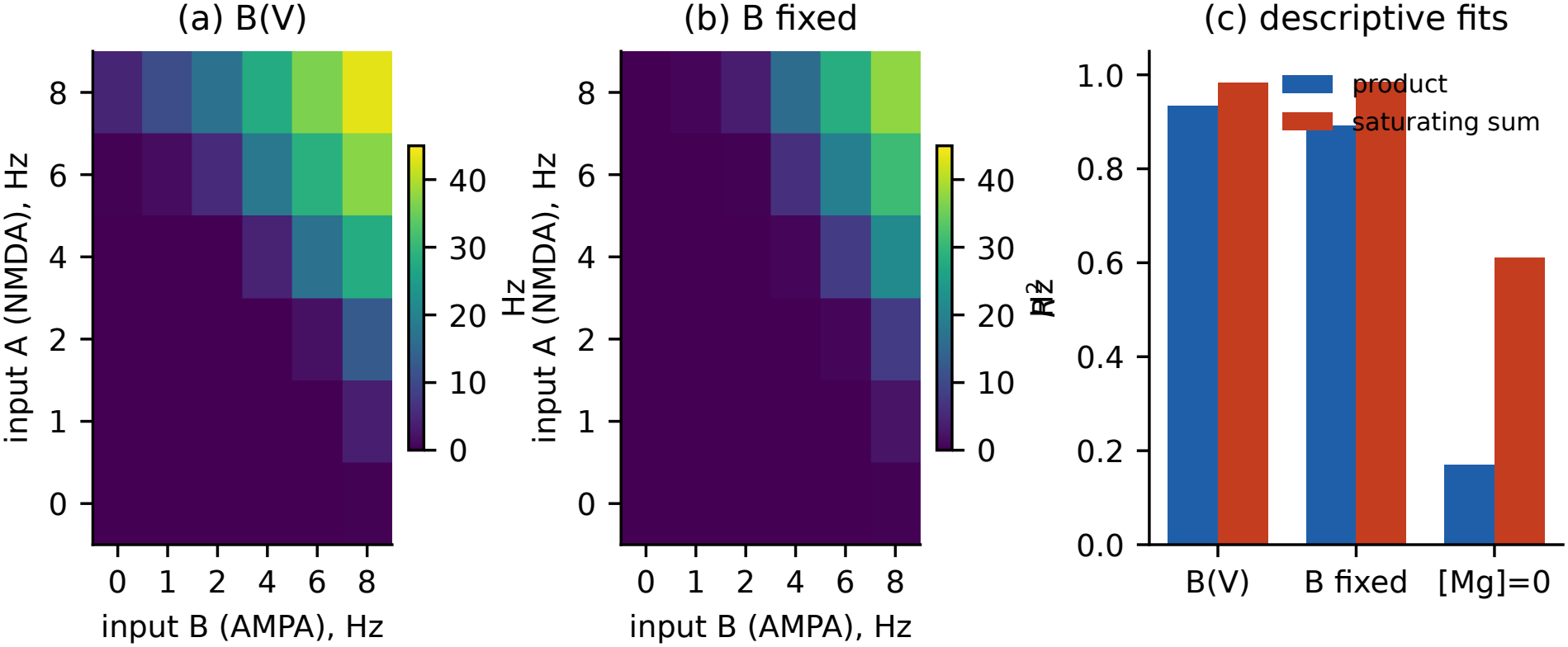
The Mg block is required for the interaction. (a) Static response matrix with the normal voltage-dependent block *B*(*V*). (b) Response matrix with the block fixed at its resting value (*B* = 0.13). (c) *R*^2^ of a one-parameter product (blue) and a three-parameter saturating sum (red) for the three conditions. With the block fixed or removed, the response is better described as a saturating sum; with [Mg] = 0 the product fit collapses.

## Data and code availability

All simulations were run with the code in this repository. The Fokker–Planck solver, the conjunctive-cell model, the trajectory generation, and the scripts that reproduce every figure and table are publicly available at https://github.com/ivanmysin/neural_multiplication.

## Author contributions

I.M. designed the study, implemented the model, performed the simulations, and wrote the manuscript.

